# Single-Cell RNA Sequencing of Muscle-Associated Cells in the Tail and Quadriceps of the Highly Regenerative Green Anole Lizard

**DOI:** 10.64898/2026.11.30.769216

**Authors:** Difei Zhu, Kartik Soni, Jisun Chin, Thomas P. Lozito, Albert E. Almada

## Abstract

The green anole lizard (*Anolis carolinensis*) has the ability to regenerate its tail following amputation, including the *de novo* formation of skeletal muscle tissue. In contrast, mammals have more limited muscle regenerative capacity. Given their evolutionary closeness to humans, lizards provide an excellent comparative model for studying the cellular mechanisms enabling highly regenerative skeletal muscle in terrestrial amniotes, which may provide insights into how to enhance human regenerative capacity. However, the cellular composition supporting lizard skeletal muscle regeneration remains poorly characterized. Here, we describe a single-cell RNA sequencing (scRNA-seq) dataset of mononuclear cells isolated from the tail and quadricep skeletal muscles of the green anole lizard. We provide a comprehensive bioinformatic workflow and highlight the utility of this resource to (1) identify distinct cell populations, (2) discover candidate cell surface markers to facilitate future cell isolation and functional studies, (3) infer signaling interactions among cell populations involved in skeletal muscle homeostasis, and (4) compare cell populations between the highly regenerative tail and non-regenerative quadriceps. Altogether, this dataset defines the cellular landscape of lizard skeletal muscle-associated cells and sets the foundation for investigating how these cell populations contribute to the highly regenerative capacity of lizards.

## Background & Summary

Many non-mammalian vertebrates, such as salamanders, frogs, zebrafish, and lizards, have the ability to regenerate appendages including arms, legs, and tails^1,2^. Among the known super-healing species, the green anole lizard (*Anolis carolinensis*) is the closest living relative to humans capable of regenerating an entire appendage (e.g., its tail) after amputation, including skeletal muscle, cartilage, adipose tissue, nerves, and skin^3,4^.

Skeletal muscle regeneration has been widely studied in mammalian systems^5,6,7,8,9,10,11^. In uninjured mouse skeletal muscle, muscle stem cells (MuSCs) reside in a quiescent state marked by expression of the transcription factor paired box 7 (*Pax7*)^5^. Upon injury, MuSCs are activated to repair damaged tissue through proliferation, migration, and differentiation^5^. This regenerative process depends on cellular interactions between resident mononuclear cells (immune cells, stromal cells, MuSCs, etc.) within the skeletal muscle microenvironment.

Single-cell RNA sequencing (scRNA-seq) provides a powerful approach to characterize heterogeneous mononuclear cell populations and their transcriptional states during skeletal muscle homeostasis and regeneration. A previous scRNA-seq study profiled mononuclear cells associated with mouse hindlimb skeletal muscle across multiple injury time points, revealing 12 cell types and notable gene expression changes among FAPs, immune cells (T cells, macrophages, and natural killer cells), and myogenic cells^6^. Their work also highlighted the role of Syndecan (Sdc) receptors in coordinating interactions between myogenic and non-myogenic populations during muscle repair^6^. Several other studies have similarly used scRNA-seq to characterize skeletal muscle cells before and after myo-injury in mammalian systems^10,11^.

In contrast, single-cell studies of highly regenerative species such as lizards remain limited, particularly those focused on skeletal muscle. A previous study used scRNA-seq to define the cell types and interactions involved in lizard tail chondrogenesis^12^. Specifically, they profiled regenerated tail tissues across multiple time points post-amputation, focusing on the blastema stage, and identified 14 distinct cell types. Their study highlighted fibroblastic connective tissue cells (FCTCs) as key contributors to lizard cartilage formation through phagocyte-dependent activation of Hedgehog signaling^12^. While this work provided important insights into blastema formation and necessary precursor cells required for lizard cartilage regeneration, the cellular composition of skeletal muscle remains largely unexplored, particularly before, during, and after muscle injury.

To address this gap, we generated scRNA-seq datasets from uninjured tail and quadriceps skeletal muscles of the green anole lizard using the 10x Genomics Chromium platform. We provide a bioinformatic workflow for assessing high-quality cells for downstream scRNA-seq analysis. Specifically, we identify 15 myofiber-associated cell types based on canonical marker gene expression, further supported by gene ontology (GO) enrichment analysis. We uncover 1,453 putative surface markers that may facilitate future FACS-based isolation of specific cell populations. We infer ligand-receptor interactions from our scRNA-seq datasets, including CALCR and NOTCH signaling, which are associated with the maintenance of MuSC quiescence. Lastly, we compare tail and quadriceps skeletal muscles and find similar gene expression profiles between shared cell types. Overall, our dataset provides a reference map of resting mononuclear cells associated with skeletal muscle from lizards and serves as a resource for future studies investigating how these cell populations contribute to skeletal muscle regeneration in a highly regenerative reptile.

## Methods

### Animal handling

All experiments involving the handling and use of lizards and their derived tissues were performed at the University of Southern California (USC) in accordance with the approved guidelines for animal research from the Institutional Animal Care and Use Committee (IACUC) (protocol #21509).

*Anolis carolinensis* lizards were commercially acquired from a USC-approved vendor, Carolina Biological Supply Company (Burlington, NC, USA) at approximately 12 months of age with equal proportions of male and female lizards. Lizards were housed in a vivarium with an alternating 12 h light/dark cycle using 100 W UVA/UVB bulbs. The vivarium was maintained at 24–26 °C during the light cycle and 18.5–21 °C during dark hours. The lizards were kept on a Calcium diet and 1/2-inch crickets with the addition of water mist to the cages approximately 5 times per week.

For acquiring muscle tissue, lizards were euthanized according to our approved IACUC protocols. Briefly, 25–50 µL of pH-neutralized 1% MS222 was first injected into the coelom using an insulin syringe. After loss of the righting reflex, another 25–50 µL of 50% (v/v) MS222 was injected into the coelom, followed by decapitation and double pithing of the brain and spinal cord.

### Isolation of muscle and muscle-associated mononuclear cells

Two sets of muscles were isolated from resting uninjured lizards: (1) quadriceps from hindlimbs and (2) tail muscle pooled from 10 lizards. Decapitated lizards were obtained in an antiseptic betadine solution. The lizard carcasses were then washed three times serially in PBS containing 1% Anti-Anti. Next, the scales and epidermis were peeled from the legs and tail. Quadriceps and tail muscles were carefully dissected using a scalpel and fine scissors and placed in separate Petri dishes containing PBS with 1% Anti-Anti solution. The muscles were minced for approximately 10 minutes, placed in a 50 mL conical tube filled with 10 mL of 2% Collagenase type II in staining media (F-10 with 2% FBS), and placed at 37 °C for 1 hour with shaking at 60 rpm in a heated water bath. The slurry was homogenized with a 21 G syringe needle using a 10 mL Luer-lock syringe, and samples were further incubated at 37 °C for 30 minutes with shaking at 60 rpm in a heated water bath. The cellular homogenate was then resuspended in 40 mL PBS and passed through a 70 µm strainer followed by a 40 µm strainer. The cells were centrifuged at 500 x g for 5 minutes. Cells were resuspended in 1 mL of staining media, and red blood cell (RBC) lysis was done by adding 500 µL of 1x RBC lysis buffer for 10 minutes on ice. The cells were washed by adding 50 mL of PBS, centrifuged again at 500 x g for 5 minutes at 4 °C, resuspended in 1 mL of staining media, and counted using a hemocytometer. Aliquots of each sample were prepared, making sure that the cell suspension contained no more than 1×10^6^ cells/mL. Approximately 100,000 cells were used for single-color controls (Propidium iodide, Calcein Blue AM) and an unstained cell aliquot (25,000 cells per control) for performing compensation during FACS. Ten minutes prior to sorting, the viability dyes (Propidium iodide and Calcein Blue AM) were added to the sample.

### Isolation of freshly sorted muscle-associated mononuclear cells using FACS

Myofiber-associated mononuclear cells were isolated by FACS with a BD FACSAria using a 70 µm nozzle. Compensation for PI and Calcein Blue AM was performed using single-color controls and positive gates for PI and Calcein Blue AM were determined using fluorescent-minus-one (FMO) control cells. Approximately 100,000 cells (PI-/Calcein Blue AM+) were collected for each sample in a tube containing 0.04% BSA in PBS and sent for scRNA-seq on the 10x Genomics platform at the USC Molecular Genomics Core facility.

### Bioinformatic Analysis

#### Raw sequencing data processing

Raw sequencing data (FASTQ files) generated using the 10x Genomics Chromium Single Cell 3’ v3 platform were processed using Cell Ranger 8.0.1^13^. Two versions of the *Anolis carolinensis* reference genome and corresponding gene annotations were obtained from Ensembl (AnoCar 2.0, GCA_000090745.2) and NCBI RefSeq (rAnoCar3.1.pri, GCF_035594765.1)^14,15^. Cell Ranger-compatible references were generated for each genome version using the cellranger mkref pipeline^13^.

For both the tail and quadriceps datasets, raw reads were independently aligned to each reference genome using the cellranger count pipeline^13^. Sequencing library quality metrics are summarized in Tables 1 and 2. The AnoCar 2.0 reference was used specifically to calculate the percentage of mitochondrial transcripts for cell-level quality control, whereas the rAnoCar3.1.pri reference was used to generate the gene expression count matrices used for all subsequent analyses.

**Table 1.** Summary of sequencing and read-alignment metrics for the tail and quadriceps datasets from Cell Ranger.

| **Sample<br>(Reference genome)** | **Number of reads** | **Sequencing saturation** | **Valid barcodes** | **Valid UMIs** | **Reads mapped confidently to genome** |
|---|---|---|---|---|---|
| Tail<br>(AnoCar2.0) | 234,051,555 | 59.10% | 97.20% | 99.90% | 84.50% |
| Tail<br>(rAnoCar3.1.pri) | 234,051,555 | 59.00% | 97.20% | 99.90% | 84.30% |
| Quadriceps<br>(AnoCar2.0) | 272,918,299 | 73.80% | 97.10% | 99.90% | 84.40% |
| Quadriceps<br>(rAnoCar3.1.pri) | 272,918,299 | 73.70% | 97.10% | 99.90% | 83.30% |

**Table 2.**
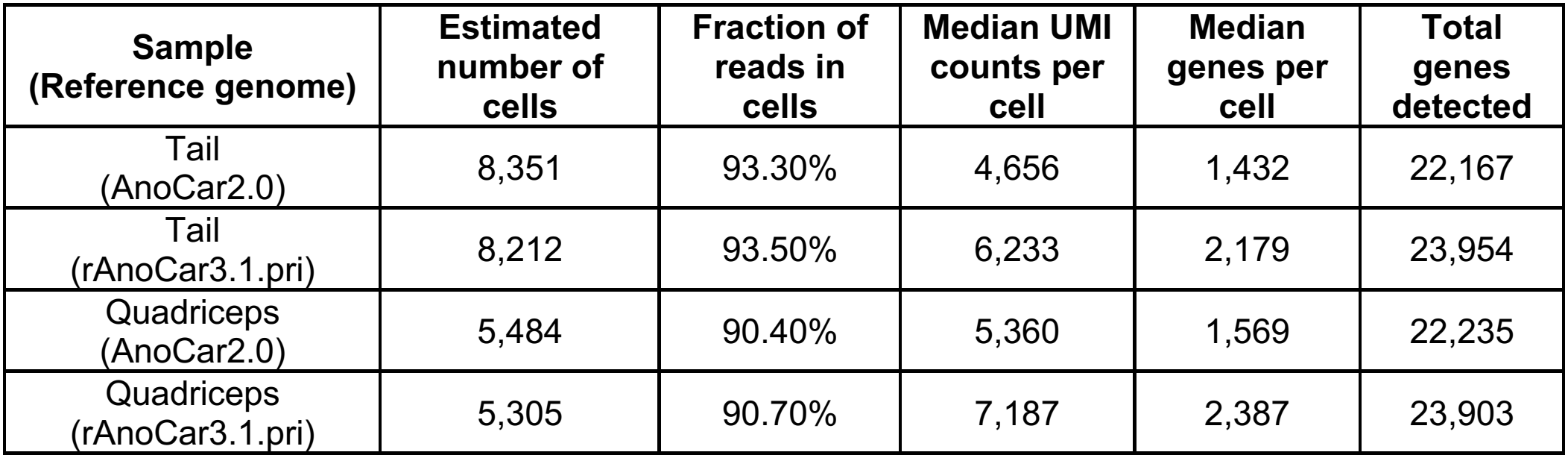
Summary of cell-level metrics for the tail and quadriceps datasets from Cell Ranger.

#### scRNA-seq data preprocessing, integration, and annotation

The Cell Ranger filtered gene-cell matrices for the tail and quadriceps datasets were imported into R 4.4.2. Preprocessing, integration, and annotation were performed using Seurat 5.2.1^16,17^. Because mitochondrial genes were not annotated in the rAnoCar3.1.pri reference, the percentage of mitochondrial transcripts was calculated using the AnoCar2.0 matrices and transferred to the corresponding rAnoCar3.1.pri matrices by matching barcodes. Cells with more than 500 detected genes and less than 5% mitochondrial transcripts were retained for downstream analyses.

The filtered data were normalized using the LogNormalize method, and the 2,000 most variable genes were selected for principal component analysis (PCA)^18^. The tail and quadriceps datasets were integrated using Harmony to account for batch effects^19^. A shared nearest-neighbor graph was constructed using the first 30 Harmony dimensions, and clusters were identified using the Louvain algorithm with a resolution of 0.2. t-SNE was used for low-dimensional visualization. Clusters were annotated using previously reported cell-type markers from mammalian studies. Cell-type-specific differentially expressed genes (DEGs) were identified using Seurat’s FindAllMarkers function with the Wilcoxon rank-sum test. DEGs were filtered based on a log2 fold change (log2FC) greater than 1 and an adjusted *P* value (p_adj) less than 0.05.

#### Cross-species ortholog mapping

Cross-species orthologs were identified using reciprocal protein BLAST searches. Protein sequences and gene annotations for *Anolis carolinensis* (AnoCar v3.1), *Mus musculus* (GRCm38) and *Homo sapiens* (GRCh38) were obtained from NCBI (RefSeq assembly accessions GCF_035594765.1, GCF_000001635.20, GCF_000001405.40; accessed 12/19/2025). For genes encoding multiple protein isoforms, the longest amino-acid sequence was retained. Pairwise, bidirectional protein BLAST searches were performed using BLASTP v2.17.0, with an E-value threshold of 1×10^-5^. Results were reported in tabular format, and the highest-scoring target sequence was retained for each query. Candidate one-to-one orthologs were defined as reciprocal best hits between each species pair. Candidate orthologs were further filtered for concordance between gene annotations, allowing for species-specific capitalization of gene symbols (for example, pax7/Pax7/PAX7).

#### Gene ontology analysis

For gene ontology (GO) analysis, lizard genes were mapped to human orthologs prior to differential expression analysis. Cell-type-specific DEGs with log2FC > 1 and p_adj < 0.05 were used for GO enrichment analysis using enrichR 3.4 and the GO Biological Process 2026 database^20,21^. For each cell type, the top 10 significant GO terms ranked by adjusted *P* value were selected for visualization. Gene ratio was calculated for each GO term as the number of input genes associated with that term divided by the total number of input genes for the corresponding cell type.

#### Identification of cell surface markers

Human cell surface genes were obtained from two publicly available databases: the Subcellular Location dataset from The Human Protein Atlas and the CSPA-validated surfaceome dataset from the Cell Surface Protein Atlas^22,23^. From the Human Protein Atlas, genes encoding proteins localized to the plasma membrane or cell junctions were retained. The union of genes from both databases was used as the human cell surface gene set. To identify lizard cell surface markers, human genes were mapped to their lizard orthologs. Cell-type-specific DEGs (log2FC > 1 and p_adj < 0.05) that matched the resulting lizard cell surface gene set were identified as putative cell surface markers (**Figure 4a**).

#### Inference of cell-to-cell signaling networks

Intercellular signaling pathways were inferred using CellChat 2.1.2^24,25^. The human ligand–receptor (LR) interaction database was used, including the Secreted Signaling, ECM-Receptor, and Cell–Cell Contact categories to capture protein-mediated interactions. Overexpressed signaling genes and LR interactions were identified from the lizard scRNA-seq expression data converted to human orthologs. Genes and signaling interactions identified in this analysis are reported using human gene nomenclature. Gene expression data were projected onto the experimentally validated human protein–protein interaction (PPI) network to reduce the effects of transcript dropout. Cell–cell communication probabilities for individual LR pairs were calculated using the trimean method, which sets the average expression to zero when a gene is expressed in fewer than 25% of cells in a cell population. Significant LR interactions were then summarized at the signaling pathway level. An aggregated cell–cell communication network was constructed by counting significant LR interactions and summing their communication probabilities between each pair of cell types. For each cell type, overall outgoing and incoming communication strengths were calculated by summing interaction weights across all target and source cell types, respectively. For CALCR and NOTCH signaling, the relative contributions of individual LR pairs were calculated from their inferred communication probabilities. Each cell type’s role as a sender or receiver in each pathway was characterized using network centrality analysis based on outgoing and incoming communication strengths, respectively.

#### Comparison between tail and quadriceps

For each of the tail and quadriceps datasets, the proportion of each cell type relative to the total cell count was calculated. To compare gene expression profiles between tail and quadriceps, average normalized expression was calculated for each cell type within each tissue. Pearson correlation coefficients were then calculated between the average expression profiles of corresponding cell types in the tail and quadriceps.

### Data Records

Data generated in the paper will be deposited in the Gene Expression Omnibus (GEO) database.

### Technical Validation

#### Genome annotation comparison

To ensure comprehensive gene detection in our scRNA-seq data, we compared the newly assembled green anole lizard genome (rAnoCar3.1.pri) with the earlier AnoCar2.0 version^14,15^. Using rAnoCar3.1.pri, we observed higher median numbers of UMIs and detected genes per cell in both the tail and quadriceps datasets compared with AnoCar2.0 (**Table 2**). We further compared the annotated gene names represented in the Cell Ranger count matrices generated from the two references. The two references shared 8,955 annotated genes, while rAnoCar3.1.pri provided an additional 5,545 annotated genes not represented in AnoCar2.0 (**Supplementary Fig. S1a**). These results indicate that rAnoCar3.1.pri provides more comprehensive gene annotation and improved gene detection for downstream analysis. One limitation of rAnoCar3.1.pri is the lack of mitochondrial gene annotations, which are commonly used for cell-level quality control in scRNA-seq analysis^26^. Therefore, mitochondrial transcript percentages were calculated using the AnoCar2.0 reference and transferred to the corresponding rAnoCar3.1.pri cells by matching cell barcodes.

#### Single-cell RNA quality assessment

After removing low-quality cells, 7,179 tail cells and 4,469 quadriceps cells were retained for downstream analysis. Median UMI counts per cell were 6,657 for tail and 7,837 for quadriceps; median detected gene counts were 2,283 and 2,551, respectively (**Fig. 2a,b**). The majority of cells fell below the 5% mitochondrial gene threshold (**Fig. 2c**). UMI counts and the number of detected genes were strongly correlated (Pearson’s *r* = 0.92; **Fig. 2d**), supporting the overall quality of the datasets for downstream analyses.

**Figure 1:**
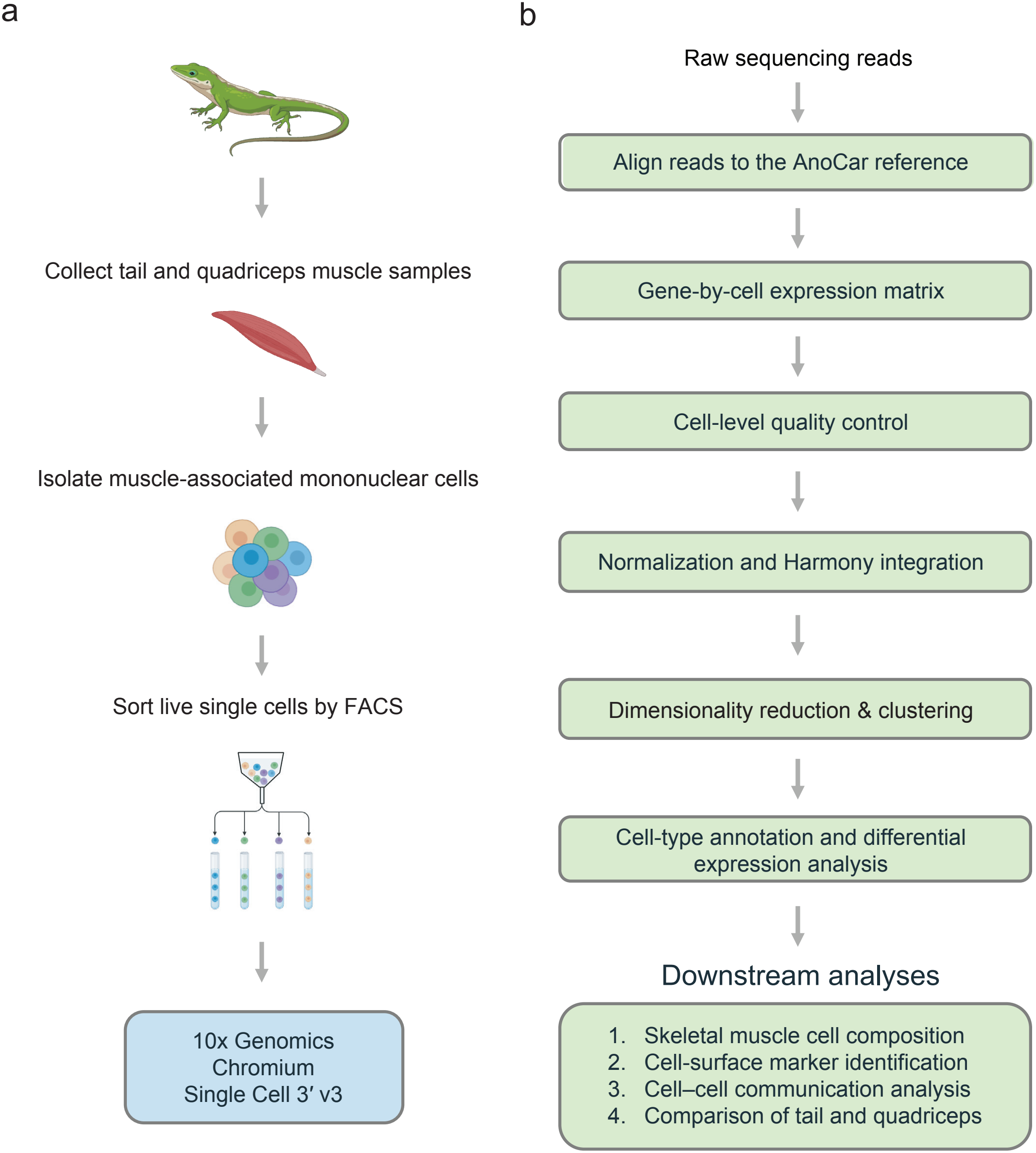
Experimental and bioinformatic workflow for scRNA-seq of lizard skeletal muscle. (**a**) Experimental workflow. Tail and quadriceps skeletal muscle samples were collected from 10 green anole lizards. Mononuclear cells were isolated from each tissue, sorted by fluorescence-activated cell sorting (FACS), and processed for scRNA-seq using the 10x Genomics Chromium Single Cell 3ʹ v3 platform. (**b**) Workflow for scRNA-seq data processing and downstream analyses. Panel a created in BioRender. Zhu, J. (2026) https://BioRender.com/j8f9m8o

**Figure 2:**
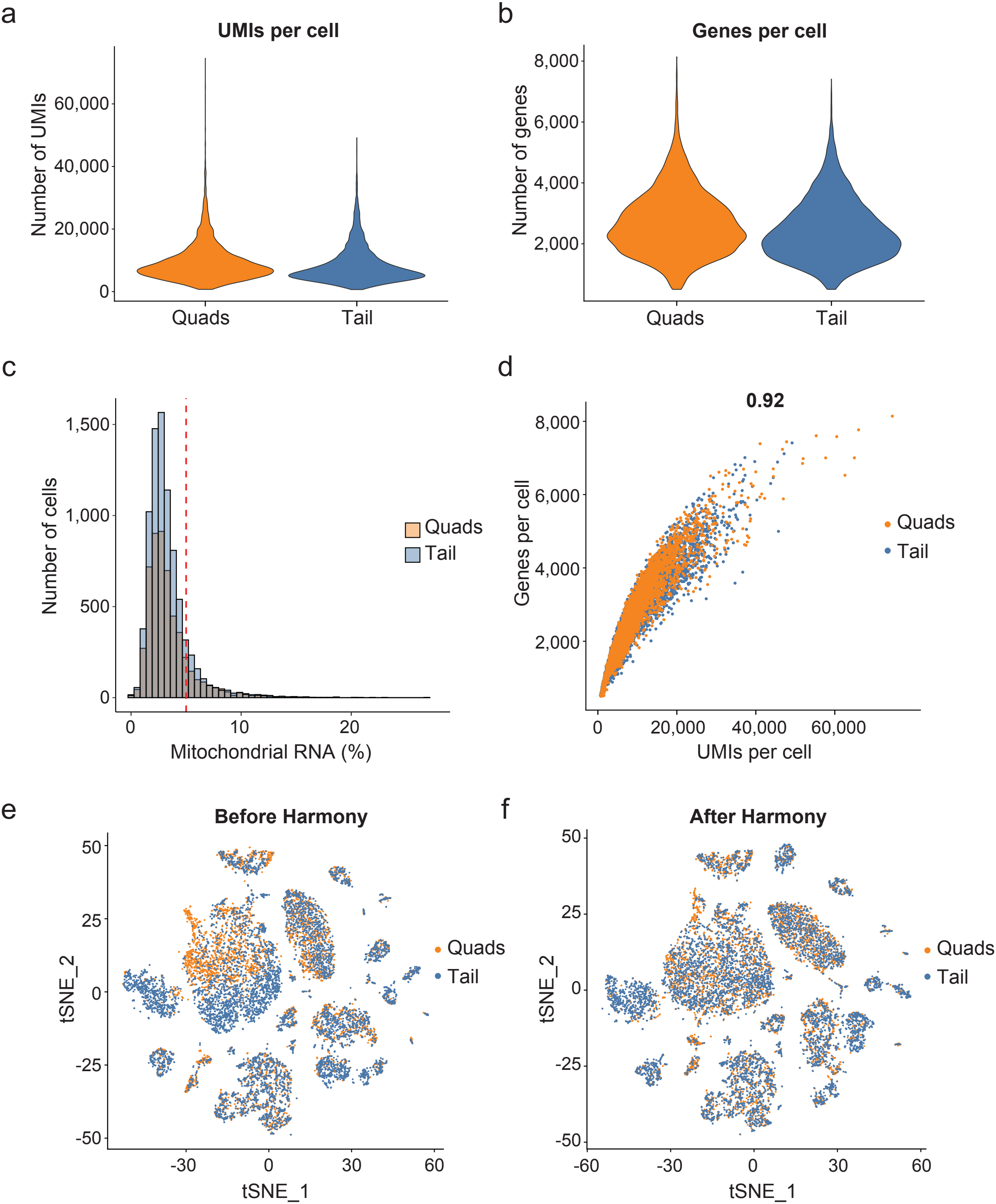
Quality control of scRNA-seq datasets from lizard tail and quadriceps muscle-associated cells. (**a,b**) Violin plots showing the distributions of (**a**) unique molecular identifier (UMI) counts and (**b**) detected genes per cell in tail and quadriceps samples. (**c**) Histogram showing the distribution of the percentage of mitochondrial transcripts per cell in the raw data. The red dashed line indicates the 5% threshold used for cell filtering. (**d**) Scatterplot showing the relationship between the detected gene counts and UMI counts across cells (Pearson’s *r* = 0.92). (**e,f**) t-distributed stochastic neighbor embedding (t-SNE) plots showing the clustering of tail and quadriceps cells before and after Harmony integration.

Since the tail and quadriceps datasets were sequenced separately, Harmony was applied to reduce technical differences between the two samples. Comparison of the t-SNE plots before and after Harmony integration showed improved mixing of tail and quadriceps cells, suggesting reduced batch effects (**Fig. 2e,f**).

#### Cellular composition of lizard skeletal muscle

Based on established cell identity marker genes, we identified 15 cell types in lizard skeletal muscle, including three fibro-adipogenic progenitor (FAP) populations, muscle stem cells (MuSCs), smooth muscle cells, endothelial cells, lymphatic endothelial cells (LECs), neural/glial cells, oligodendrocytes, macrophages, T cells, B cells, natural killer cells, bone marrow stem cells, and megakaryocytes (**Fig. 3a,b**). The three FAP populations showed distinct expression profiles, with *pdgfra* and *mfap5* highly expressed in FAPs 1, *pcolce2* and *postn* highly expressed in FAPs 2, and *wnt5a* and *lox* highly expressed in FAPs 3, highlighting FAP heterogeneity in resting skeletal muscle, consistent with findings in human and mouse studies^27,28,29^. MuSCs expressed both the quiescent marker *pax7* and the early activation marker *myf5,* suggesting potentially different cellular states within the MuSC population^30^. Other major cell types were identified by canonical markers, including macrophages (*marco, csf1r*)^31,32^, endothelial cells (*flt1, pecam1*)^33^, and smooth muscle cells (*lmod1, acta2*)^34^. Most cell types showed comparable distributions of detected genes, UMI counts, and mitochondrial transcript percentages. The megakaryocyte population showed relatively lower numbers of detected genes and UMIs, as well as a lower mitochondrial transcript percentage (**Supplementary Fig. S1b**).

**Figure 3:**
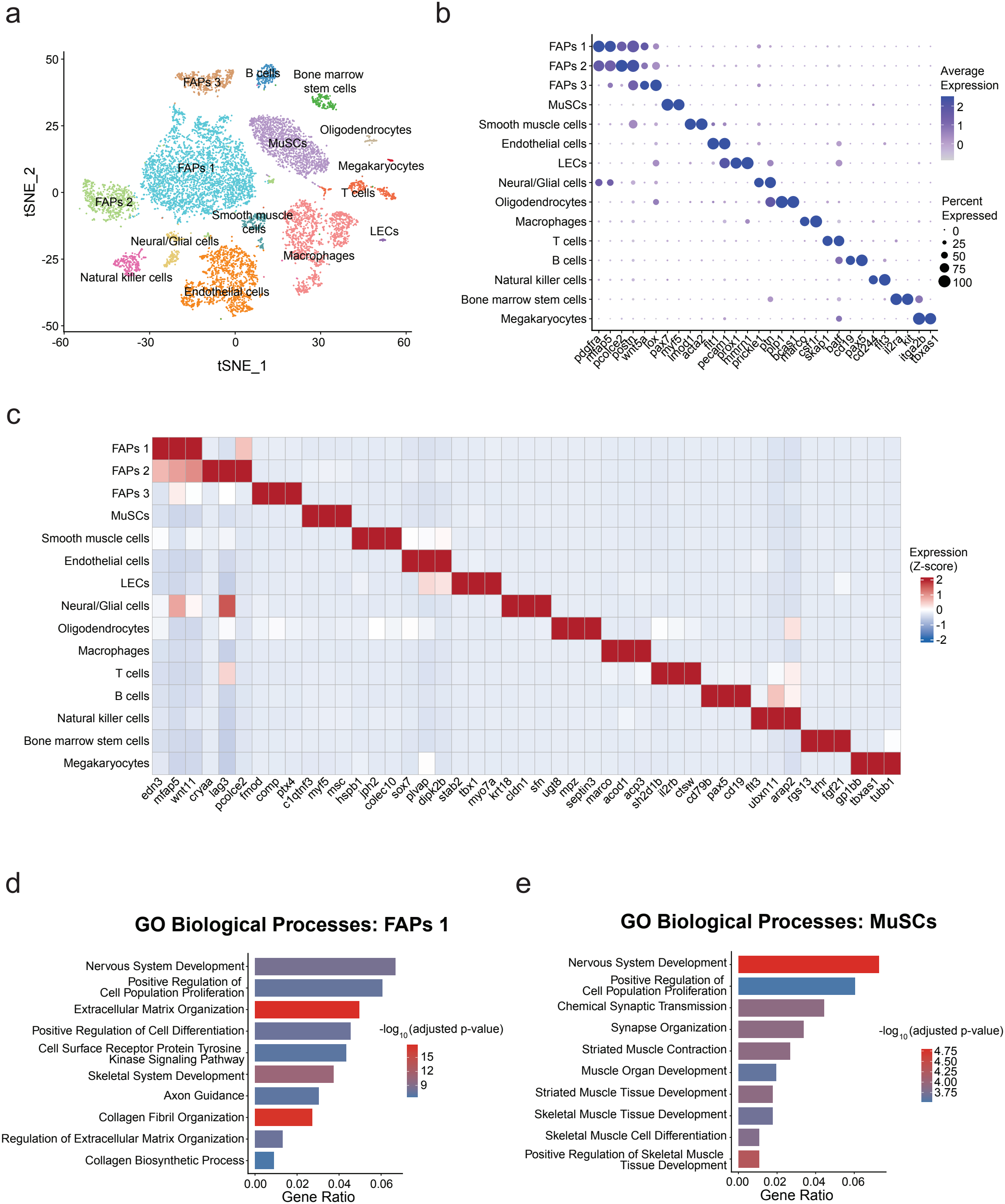
Lizard skeletal muscle-associated cell types identified by scRNA-seq analysis. (**a**) t-SNE plot showing the 15 annotated cell types among 7,179 tail cells and 4,469 quadriceps cells. (**b**) Dot plot showing the average expression of canonical marker genes across cell types. (**c**) Heatmap showing the top three positively differentially expressed genes (DEGs) for each cell type, selected based on log2FC and the percentage of cells expressing each gene. Gene expression is shown as average normalized expression, Z-scored across cell types for each gene. (**d,e**) Bar plots showing the top 10 significantly enriched Gene Ontology (GO) Biological Process terms for (**d**) FAPs 1 and (**e**) MuSCs. GO terms are ranked by gene ratio, calculated as the number of input DEGs associated with a term divided by the total number of input DEGs. Bar length represents gene ratio, and color indicates enrichment significance as −log_10_(adjusted *P* value).

To further characterize the transcriptional profiles of the annotated cell types, we identified cell-type-specific DEGs (**Fig. 3c**; **Supplementary Table S1**). GO enrichment analysis further supported the functional identities of all the annotated cell types (**Fig. 3d,e**; **Supplementary Fig. S2**). For example, FAPs 1 were enriched for biological processes related to extracellular matrix organization, collagen fibril organization, and collagen biosynthetic process (**Fig. 3d**), consistent with the mesenchymal properties of FAPs within skeletal muscle^35^. MuSCs were enriched for muscle-related processes, including striated muscle contraction, muscle organ development, and skeletal muscle cell differentiation (**Fig. 3e**), supporting their myogenic identity^30,36^. Together, these analyses identified distinct cell populations and transcriptional programs within uninjured lizard skeletal muscle.

#### Candidate cell surface markers in lizard skeletal muscle

One of the major benefits of scRNA-seq is the ability to identify cell surface marker genes that uniquely mark individual cell types, potentially enabling their isolation by FACS for future molecular and functional interrogation. Thus, we identified 1,453 unique cell surface markers enriched in lizard muscle-associated cells (**Fig. 4a,b; Supplementary Table S2**). We selected candidate surface marker genes for each of the 15 cell types based on evidence from previous studies that their encoded proteins were either used for FACS isolation in mice or humans or experimentally validated as cell surface proteins (**Fig. 4c–f; Supplementary Fig. S3**). For example, *pdgfra* was highly enriched in the FAP populations and has previously been used to isolate FAPs from healthy and diseased mouse skeletal muscle by FACS^37^ (**Fig. 4c**). *calcr* was specifically expressed in the MuSC population and was shown to be robustly expressed on the plasma membrane of quiescent satellite cells in mice^38^ (**Fig. 4d**). *csf1r*, which encodes the cell-surface receptor for *csf1* involved in immune cell differentiation, was highly enriched in macrophages and has been used to identify macrophages in human pancreatic ductal adenocarcinoma tissue^31^ (**Fig. 4e**). Similarly, *flt1*, which encodes a cell-surface vascular endothelial growth factor receptor expressed by endothelial cells, has been used to stain endothelial cells from mouse skeletal muscle for flow cytometry^39^ (**Fig. 4f**). Together, these findings provide a resource of candidate cell surface markers for the future isolation and functional study of lizard skeletal muscle cell populations.

**Figure 4:**
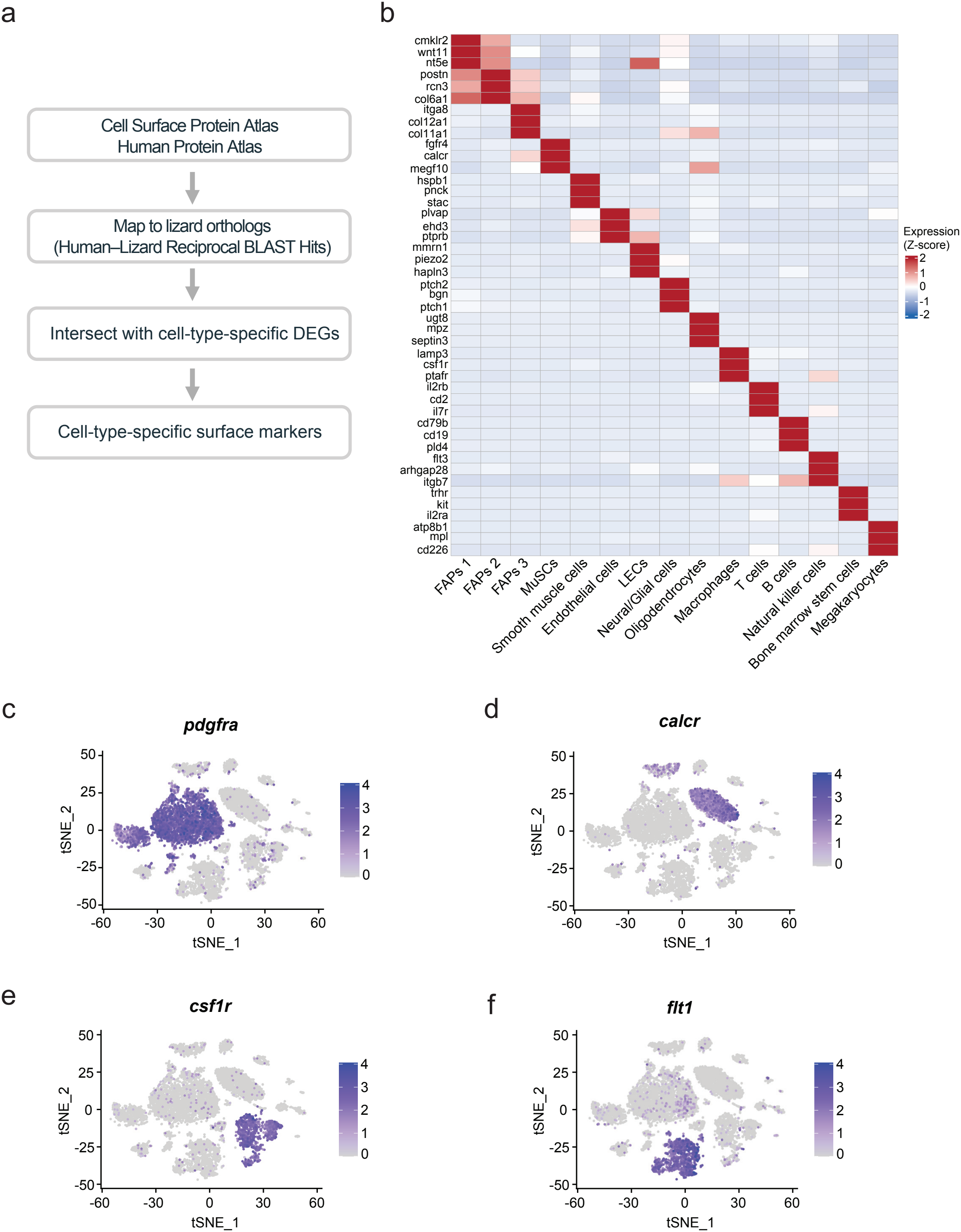
Candidate cell surface markers of key muscle-associated cell types. (**a**) Workflow for identifying cell-type-specific surface markers using publicly available human cell-surface protein databases and human–lizard ortholog mapping. (**b**) Heatmap showing the top three differentially expressed cell-surface markers for each cell type, selected based on log2FC and the percentage of cells expressing each gene. Gene expression is represented as Z-scaled average normalized expression across cell types. (**c–f**) Feature plots showing the expression of candidate cell-surface markers supported by previous studies in (**c**) FAPs (*pdgfra*), (**d**) MuSCs (*calcr*), (**e**) macrophages (*csf1r*), and (**f**) endothelial cells (*flt1*).

#### Intercellular signaling pathways associated with MuSC quiescence

Studies in mammals have shown that cell–cell communication is critical for maintaining muscle homeostasis and directing cells towards regenerative fates^39,40,41,42^. To characterize intercellular communication among lizard myofiber-associated cells, we inferred ligand–receptor (LR) interactions among the 15 cell populations using CellChat^24,25^. Overall, we identified 583 LR pairs across 109 signaling pathways among the 15 cell populations (**Supplementary Table S3; Supplementary Fig. S4**). FAP populations and neural/glial cells showed greater outgoing than incoming signaling strength, whereas several immune cell populations, including macrophages, T cells, B cells, and natural killer cells, showed greater incoming than outgoing signaling strength (**Fig. 5a**).

**Figure 5:**
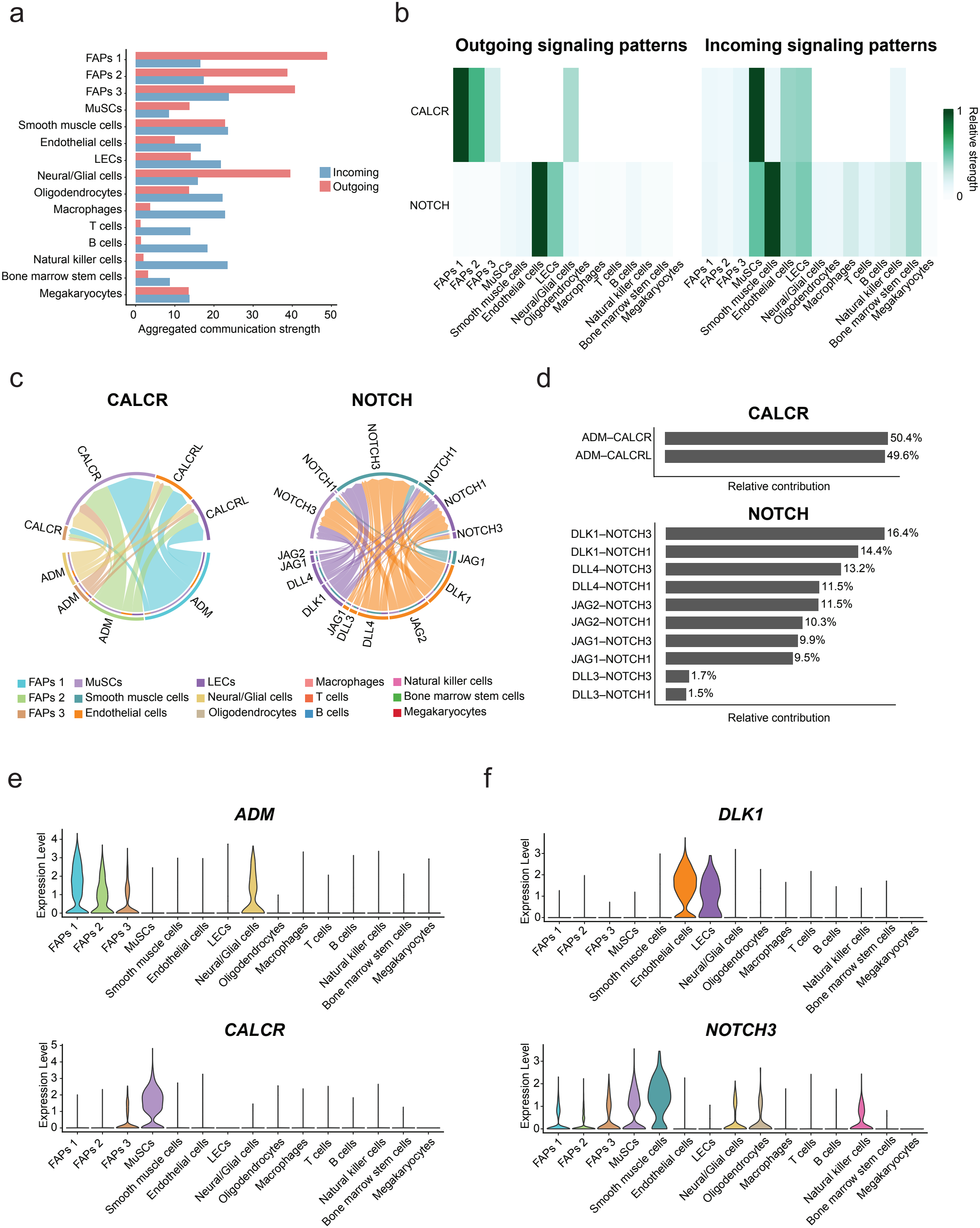
Inferred cell–cell signaling pathways among lizard muscle-associated cell types. (**a**) Bar plot summarizing outgoing and incoming communication strengths for each cell type. Outgoing communication strength was calculated as the sum of interaction weights from each cell type to all target cell types, whereas incoming communication strength was calculated as the sum of interaction weights from all source cell types to each cell type. (**b**) Heatmaps showing the relative outgoing and incoming signaling roles of each cell type in the CALCR and NOTCH pathways, based on CellChat network centrality analysis. Colors indicate row-scaled signaling strength across cell types within each pathway. (**c**) Chord diagrams showing inferred ligand–receptor (LR) interactions among selected cell types in the CALCR and NOTCH pathways. The main sender and receiver cell types were selected for visualization based on the highest summed weights of outgoing and incoming interactions, respectively. Chord thickness represents interaction strength. (**d**) Bar plots showing the relative contribution of each LR pair within the CALCR and NOTCH signaling pathways. (**e,f**) Violin plots showing normalized expression of the ligand and receptor genes across cell types for LR pairs with the highest relative contributions to CALCR and NOTCH signaling.

We identified CALCR and NOTCH signaling in our datasets. These pathways have previously been reported to regulate MuSC quiescence in uninjured mammalian skeletal muscle^40,41^. In the CALCR pathway, FAP populations and neural/glial cells were major signal senders, while MuSCs primarily acted as signal receivers (**Fig. 5b,c**). The ADM–CALCR interaction contributed substantially (50.4%) to the overall CALCR signaling (**Fig. 5d**). Consistent with this prediction, *ADM* was highly expressed in FAPs and neural/glial cells, whereas *CALCR* was enriched in MuSCs (**Fig. 5e**). This signaling pattern is consistent with a previous study showing that FAPs serve as a source of the cytokine ADM to maintain satellite cell quiescence in neonatal pig skeletal muscle^43^.

In the NOTCH pathway, endothelial cells and LECs showed strong outgoing signaling, while MuSCs and smooth muscle cells showed prominent incoming signaling (**Fig. 5b,c**). Several LR pairs contributed to the NOTCH pathway, with DLK1–NOTCH3 showing the highest relative contribution (16.4%; **Fig. 5d**). *DLK1* was highly expressed in endothelial cells and LECs, while *NOTCH3* showed higher expression in several receiver populations, including MuSCs and smooth muscle cells (**Fig. 5f**). We also identified DLL4–NOTCH3 (13.2%) and JAG2–NOTCH3 (11.5%) interactions between endothelial cells and MuSCs, consistent with previous studies implicating NOTCH signaling in the maintenance of MuSC quiescence in uninjured mouse and human skeletal muscle^42,44^ (**Fig. 5c,d**).

Together, these analyses identify intercellular signaling networks in lizard skeletal muscle that are consistent with known mechanisms regulating MuSC quiescence in mammals and demonstrate the utility of this dataset for establishing new hypotheses regarding key signaling interactions between lizard myofiber-associated cell populations.

#### Comparison of cell composition and expression profiles between tail and quadriceps

Green anole lizards are capable of regenerating amputated tails but not limbs^3^. To investigate whether these tissues differ in the uninjured state, we compared cellular composition and gene expression profiles of tail and quadriceps skeletal muscle. The two tissues showed differences in the observed proportions of several cell populations (**Supplementary Fig. S5**). We next examined the transcriptomic profiles of matched cell types between tail and quadriceps. Average gene expression profiles were highly correlated (Pearson’s *r* > 0.9) for all corresponding cell-type pairs across the two tissues (**Fig. 6a**). For example, MuSCs showed a strong correlation between tail and quadriceps (Pearson’s *r* = 0.995; **Fig. 6b**). Genes involved in regulating myogenic activity, including *pax7, calcr, myf5,* and *myod1*^40,42,45^, were highly expressed in MuSCs from both tail and quadriceps (**Fig. 6c–f**). Altogether, these analyses show that tail and quadriceps share highly similar cellular transcriptional profiles in the uninjured state.

**Figure 6:**
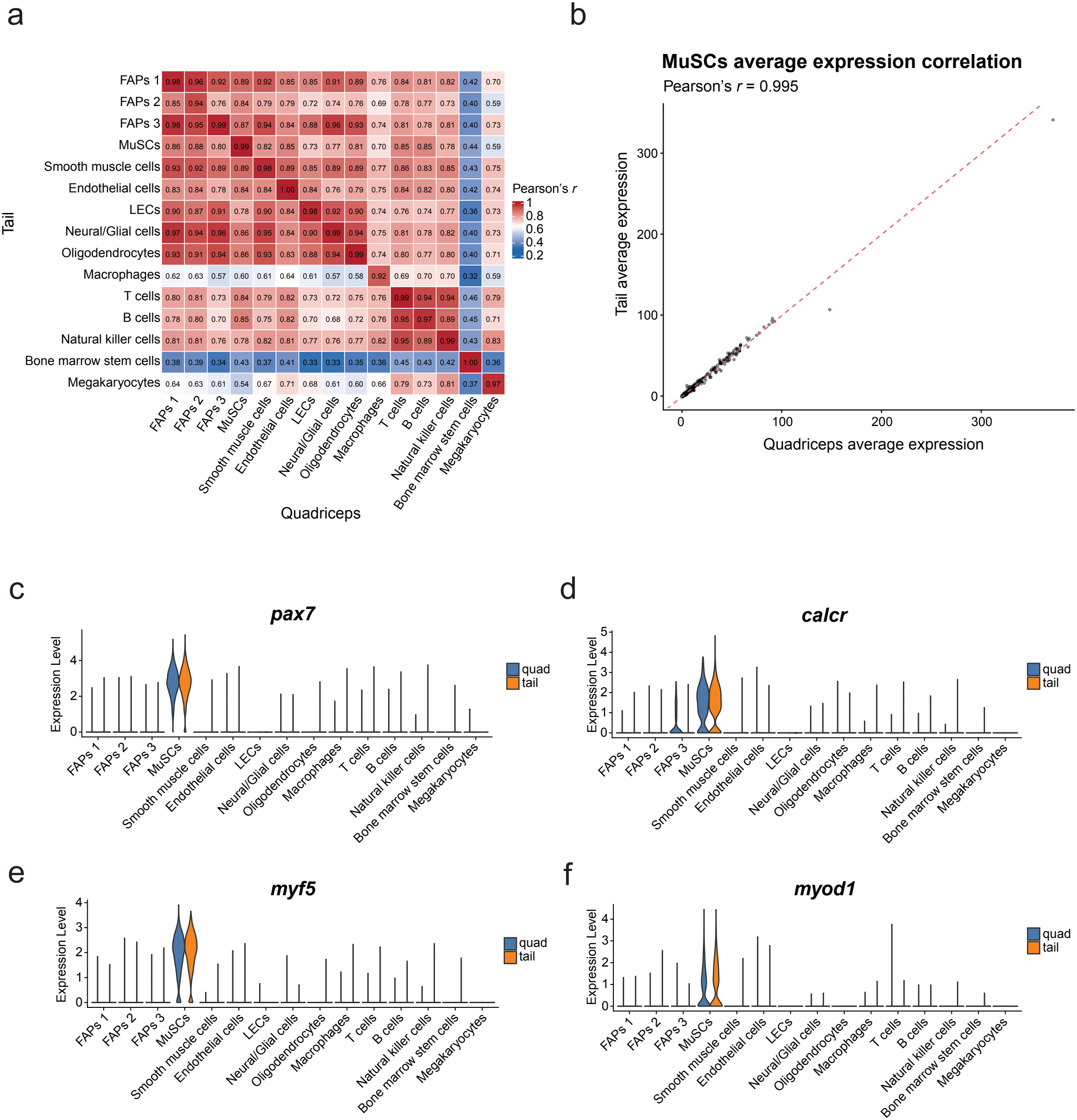
Comparison of gene expression profiles of mononuclear cell types in tail and quadriceps muscles. (**a**) Heatmap showing Pearson correlation coefficients between the average normalized expression profiles of tail cell types (rows) and quadriceps cell types (columns). (**b**) Scatter plot comparing average normalized gene expression in tail and quadriceps MuSCs. Each point represents a gene. The red dashed line indicates *y = x*, where genes have equal average normalized expression in the two tissues. The Pearson correlation coefficient (*r*) is shown above the plot. (**c–f**) Violin plots showing normalized expression of the myogenic genes (**c**) *pax7*, (**d**) *calcr*, (**e**) *myf5*, and (**f**) *myod1* across cell types in quadriceps and tail.

## Code Availability

All code for processing and analyzing scRNA-seq data and generating plots is available in the GitHub repository: https://github.com/AlmadaLab/lizard_muscle_scrnaseq_analysis

## Acknowledgements

We would like to thank Stephanie Tring at the USC Molecular Genomics Core for her assistance in generating 10x Genomics scRNA-seq data.

## Author Contributions

Conceptualization: D.Z., A.E.A.; Experiments: K.S., A.E.A.; Computational Analysis: D.Z., J.C.; Writing – Original Draft, Review & Editing: D.Z.; Final Draft and Editing: D.Z., K.S., J.C., T.P.L., A.E.A

---

**Figure S1:**
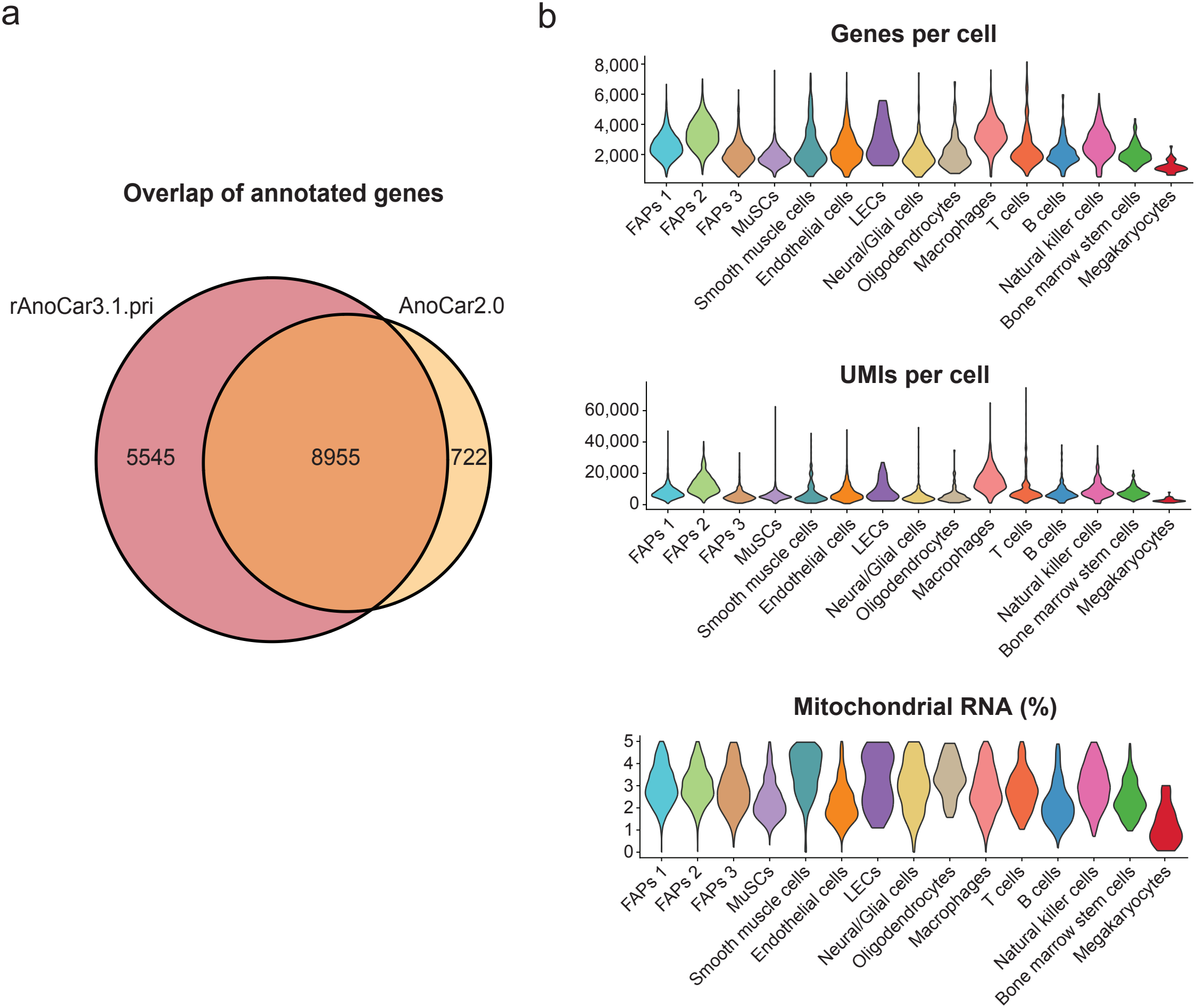
Comparison of green anole lizard genome annotations and scRNA-seq quality across cell types. (**a**) Venn diagram comparing annotated genes listed in the Cell Ranger-generated count matrices produced using the AnoCar2.0 and rAnoCar3.1.pri genome references. Numbers indicate genes unique to or shared between the two gene sets. (**b**) Violin plots showing the distributions of detected gene counts, UMI counts, and mitochondrial transcript percentages across the 15 annotated cell types.

**Figure S2:**
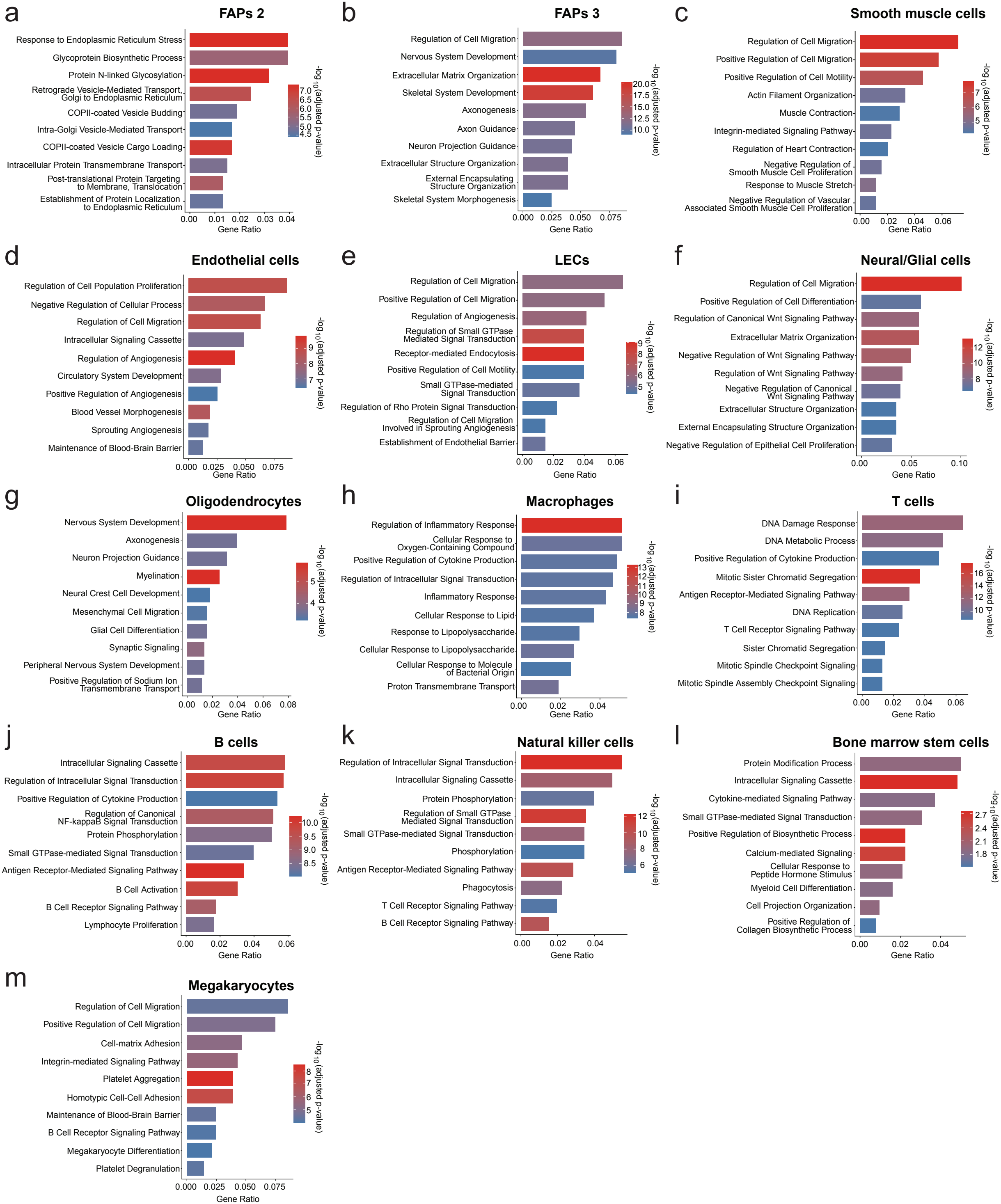
Gene Ontology (GO) Biological Process enrichment for the remaining 13 annotated cell types. (**a–m**) Bar plots showing the top 10 significantly enriched GO Biological Process terms for each cell type, based on cell-type-specific DEGs identified after mapping lizard genes to human orthologs. Terms are ranked by gene ratio, calculated as the number of input DEGs associated with a term divided by the total number of input DEGs. Bar length represents gene ratio, and color indicates enrichment significance −log10(adjusted *P* value).

**Figure S3:**
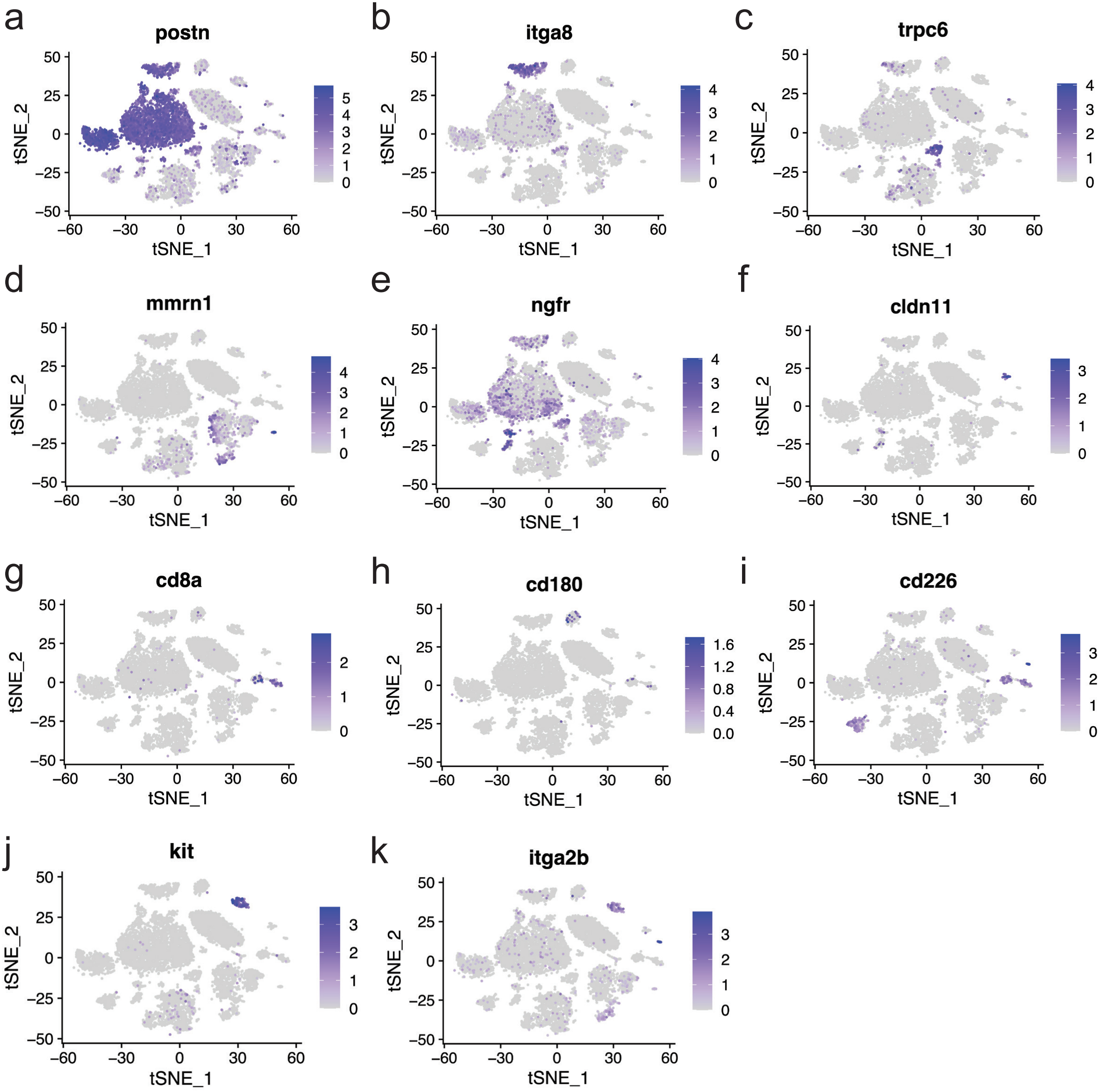
Expression of candidate cell-surface markers in the remaining 11 annotated cell types. (**a–k**) t-SNE feature plots showing the expression of candidate cell-surface markers supported by previous studies in (**a**) FAPs (*postn*), (**b**) FAPs 3 (*itga8*), (**c**) smooth muscle cells (*trpc6*), (**d**) LECs (*mmrn1*), (**e**) neural/glial cells (ngfr), (**f**) oligodendrocytes (*cldn11*), (**g**) T cells (*cd8a*), (**h**) B cells (*cd180*), (**i**) natural killer cells (*cd226*), (**j**) bone marrow stem cells (*kit*), and (**k**) megakaryocytes (*itga2b*). Gene symbols are displayed above each plot. Color indicates normalized gene expression, with the scale adjusted independently for each gene.

**Figure S4:**
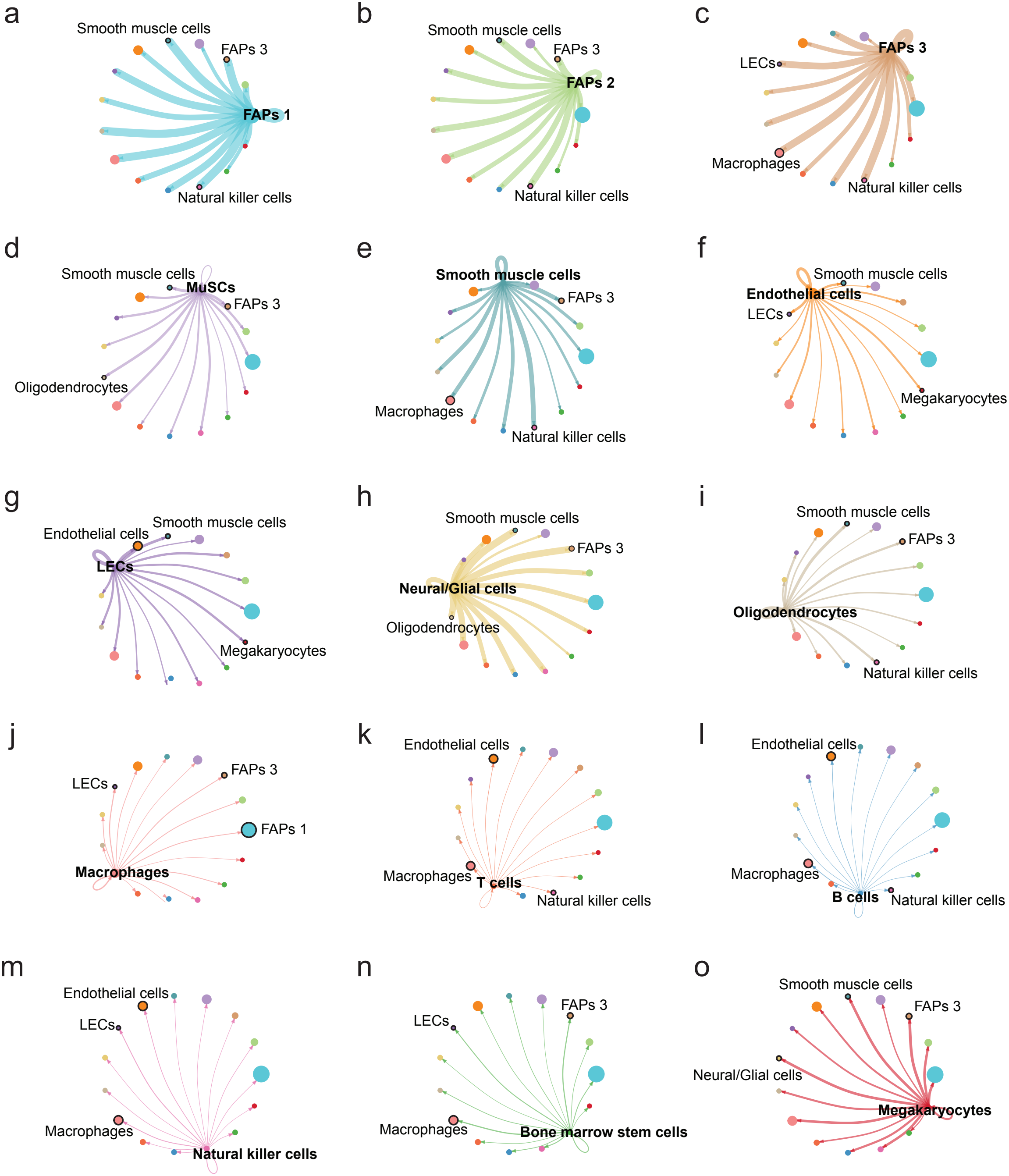
Outgoing communication networks across 15 cell types inferred by CellChat. (**a–o**) Circle plots showing outgoing communication from each cell type (bolded label) to all other cell types. For each sender, the three receiver cell types with the highest summed interaction weights across all signaling pathways are highlighted, with self-signaling excluded. Edge thickness represents interaction weight between source and target cell types, using the same scale across all panels. Node size represents the number of cells in each cell type.

**Figure S5:**
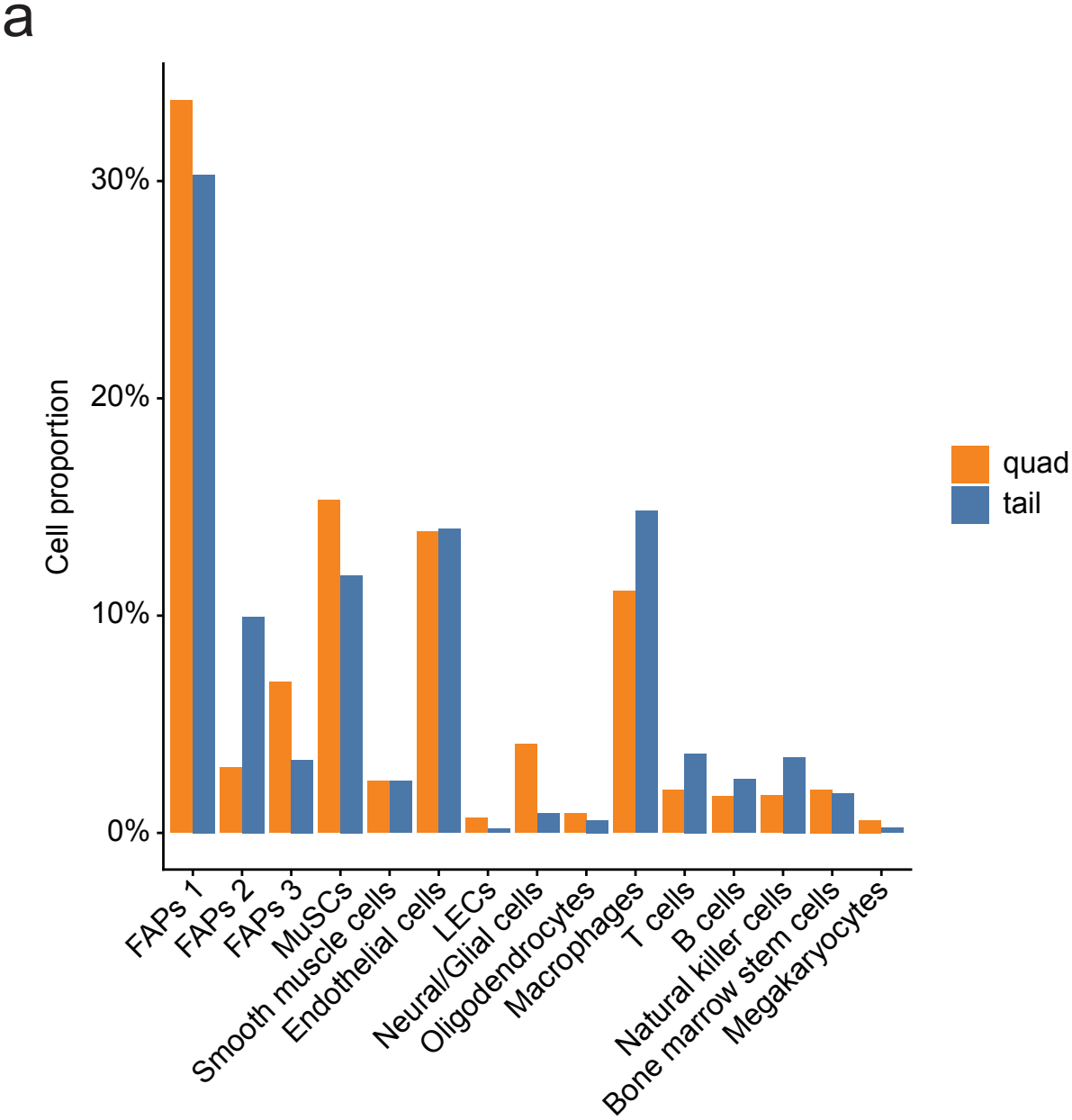
Proportions of annotated cell types in tail and quadriceps. (**a**) Grouped bar plot showing the proportion of cells assigned to each cell type in the quadriceps and tail datasets. The y-axis indicates cell proportion.

